# AneurysmDB: a vessel-bed-resolved evidence base for arterial aneurysm genetics

**DOI:** 10.64898/2026.11.30.770113

**Authors:** Suping Ding, Baoyu Gao, Jiahe Xie, Zhidong Yuan

**Author notes:** Correspondence (Z. Yuan); (J. Xie).

## Abstract

**Motivation:** Abdominal aortic, thoracic aortic and intracranial aneurysms differ in onset, rupture risk and management, yet genetic evidence is catalogued per gene rather than per gene–vessel pair.

**Results:** AneurysmDB integrates 17 public sources into gene-by-vascular-bed evidence over 12 named beds and 4 unassigned bins (68 tables; 1,160,008 rows). Eighteen of 21 reference genes peak in the bed expected from their clinical genetics (p = 1.1 × 10□ □): FBN1, MYH11 and LOX attain 0.58–0.77 of the thoracic ceiling, FBN1 and LOX at or below 0.12 of the intracranial ceiling, MYH11 with no intracranial row, and THSD1, RNF213 and SOX17 with no evidence in either named aortic bed; the eight genes with genotype-specific guideline thresholds are thoracic-dominant.

**Availability and Implementation:** The resource is a SQLite database and HTML portal; version 1.0.0 is on Zenodo (https://doi.org/10.5281/zenodo.25418227).

**Contact:** (Z. Yuan); (J. Xie).

**Supplementary information:** Supplementary Note S1 is available online.

## 1 Introduction

Aortic and intracranial aneurysms are often grouped together yet are distinct diseases. Abdominal aortic aneurysm is strongly associated with smoking and atherosclerosis and treated by open or endovascular repair (Safir and Tadros 2022); thoracic aortic aneurysm in Marfan syndrome is a connective-tissue disorder driven by a defined gene (LeMaire *et al*. 2011); rupture of an intracranial aneurysm is the commonest cause of non-traumatic subarachnoid haemorrhage (Thilak *et al*. 2024). The three differ in prevalence, age at presentation, management and the robustness of replicated associations (Huguenard *et al*. 2021), although genome-wide studies find partial sharing (Song *et al*. 2024, Basty *et al*. 2026, Brennan *et al*. 2026). What is not shared is the structured evidence base: the number of independent studies examining a given gene in a given bed varies by orders of magnitude, and that number is what a reader needs to judge whether an association merits follow-up.

Clinical variant repositories, most notably ClinVar (Landrum *et al*. 2018), are organised around the variant: they record classification, curator and review confidence, but variants are submitted against conditions rather than vessel segments, and common GWAS variants are largely absent. ClinVar holds 175 records for CDKN2B-AS1 and 1,772 for CDKN2A (esearch, 2026-12-12), the two genes flanking the best-replicated intracranial locus at 9p21.3, yet none annotates aneurysm; the locus is catalogued under other phenotypes because the signal is common variation (Hitchcock and Gibson 2017, Xu *et al*. 2019).

Association aggregators adopt another framing: the GWAS Catalog (Buniello *et al*. 2019) archives published associations and Open Targets (Ochoa *et al*. 2023) scores gene–disease links, both against disease-ontology terms that do not separate vessel beds; a score against “aortic aneurysm” cannot tell thoracic from abdominal evidence. Resources that do carry bed annotation are specialised catalogues restricted to one bed, so cross-bed comparisons are assembled by hand, if at all.

No single resource answers how much independent genetic evidence supports a gene in intracranial aneurysm as against abdominal aortic aneurysm. The answer can be assembled from separate public datasets but cannot be retrieved from any one of them, and the comparison is needed to separate shared genetic signal from shared citation or annotation bias.

AneurysmDB integrates 17 public sources under one schema, maps every evidence record to a vascular bed (the territory from which study samples were derived, not merely a discrete artery), and links layers usually kept apart: gene-level evidence, variants, GWAS associations, causal inference and dataset-to-publication provenance. Five retrieval routes that could not be used are declared rather than omitted, so a blocked route is not mistaken for absence of evidence.

Two design principles follow. First, unresolved vessel assignment is an explicit category, not a curation failure: four bins retain the 53% of evidence rows that could not be assigned to a bed, so users can see how much evidence lacks spatial resolution. Second, scores computed within a partition are not comparable across partitions without accounting for source coverage, so each score is reported beside its coverage bound (Section 3.2).

These choices enable a comparison current resources do not support: which genes carry stronger evidence in one bed than another, and whether that ordering agrees with clinical genetics and management. We test this on 21 genes with well-characterised expected beds. Eighteen genes localise as predicted, and the three outliers are themselves informative.

## 2 Materials and methods

### Phenotype definition

Each text is assigned to at most one bed by declared inclusion patterns and an exclusion list that takes precedence over any positive match. The assignment is deterministic and the full scope contract is published in the portal’s Overview tab.

### Evidence fusion

Per gene, bed and source, a strength in [0,1] is computed from record counts with logarithmic saturation at a declared per-source cap, or taken from the source’s own classification. Weights are declared, not fitted, in four tiers: 1.00 for the four highest-weight resources (ClinGen (Rehm *et al*. 2015), the curated Aneurysm Gene Database (Sun *et al*. 2018), the OMIM MIM–gene cross-reference and Orphanet), 0.70 for the variant registries (ClinVar, HTAADVar), 0.55 for statistical associations (GWAS, curated loci) and 0.30 for the aggregated machine-scored platforms (Open Targets and the PharmGKB accession proxy carried by mygene.info), summing to 7.10; 7.10 is a normaliser, not a quantity, so only weight ratios enter a comparison. The order follows the unit of evidence rather than its volume. Count-based strengths are min(1, log(1+n)/log(1+cap)) with caps of 8 (AGD), 30 (ClinVar), 20 (HTAADVar), 12 (GWAS) and 6 (curated loci), multiplied by a declared quality factor; OMIM MIM–gene links, which carry no vessel-bed assertion and populate only residue bins, take min(1, 0.45 + 0.15n); ClinGen, Orphanet and Open Targets contribute their own classification and the PharmGKB proxy is fixed at 0.35. Random redrawing (two thousand times), equal weights or inverted order leaves 17–19 of the 21 panel genes in their expected bed (results/weight_perturbation.json); removing one source in turn spans 16–19, with 16 of 20 testable genes when AGD is removed. Independence is tracked separately; only the absolute grade requires two sources for A or B.

### Three scales and the ceiling

The within-bed percentile is a midrank percentile with ties averaged. The absolute grade applies cut-offs taken from the median, 25th percentile and minimum of the reference distribution, compared at three decimals and applied at full precision. The coverage-derived ceiling (the ceiling below) is the sum of weights over the sources contributing any row to the bed, divided by the sum over all sources.

### Causal layer

cis-Mendelian randomisation per subtype (Hemani *et al*. 2018) is reported following STROBE-MR (Skrivankova *et al*. 2021), with colocalisation by coloc.abf (Giambartolomei *et al*. 2014) in whole blood (Võsa *et al*. 2021) and re-run in arterial wall and liver (GTEx Consortium 2020)); the intracranial outcome GWAS is Bakker et al. (Bakker *et al*. 2020). Instruments are cis eQTL variants at P < 5 × 10□ □, pruned by 500 kb distance rather than LD r^2^ and with F ≥ 10; a shared causal variant requires PP.H4 ≥ 0.5 (0.8 for the strong class). Effect alleles were aligned before each Wald ratio and the frequency column classified empirically (results/gwas_af_audit.json): 11.2% of shared variants in each Bakker sub-file and 22.5% in the TAA study had the opposite orientation under the published frequency, so direction remains a declared uncertainty; same_orientation and flipped overlap near MAF 0.5. Each of 56,531 tests is one gene × subtype row; BH-FDR is applied within subtype.

### Dataset links

Three routes join a dataset to a publication identifier: the deposit’s own identifier where the store exposes one, an identifier verified against an external registry, and a self-reported field carried unchecked; a fourth value marks an unparsable identifier. Title similarity alone was not accepted.

### Verification

Forty-three checks run at every build and a failure stops the release; they re-derive the portal’s counts from SQL, the registry’s row counts from source tables, the scores from the evidence matrix and the legality of every bed pair from the matrix. Every number here comes from the same database-derived facts as the tables.

### Software

Python 3.12 with pandas and numpy, SQLite, and a single HTML file with its data embedded. No API keys are needed and every row names the raw file it came from.

### Bed contrasts

Scores are compared as fractions of the ceiling implied by coverage in their own bed; the dominant bed is the largest of the three fractions, and where raw scores tie the larger fraction decides (no tie among the 21 reference genes). Twenty-one reference genes were fixed before any score was read, from assignments taken from clinical genetics: 12 thoracic aortic, 5 intracranial and 4 abdominal aortic. Each gene has one expected bed, so the chance of agreement is one in three, tested by exact binomial. This is a pre-specified consistency check against clinical expectation on an expert-curated positive-control panel, not a biological null model of gene space or a genome-wide inference. For the causal layer, Benjamini–Hochberg FDR is controlled within each subtype.

### Guideline concordance

The guideline layer is not a scoring input. It is harvested separately from the 2022 ACC/AHA aortic disease guideline (Isselbacher *et al*. 2022) and holds 27 recommendations, 21 of which name a gene.

## 3 Results

### 3.1 What the release contains

The release comprises a SQLite database (67 data tables plus sqlite_sequence: 68 tables, 1,160,008 rows including 11 internal sequence rows; build ledger excluded), a 14-tab portal generated from it, and a verification suite. Figure 1 traces sources to portal; Table 1 lists sources with mixed units (Supplementary Note S1).

**Figure 1.**
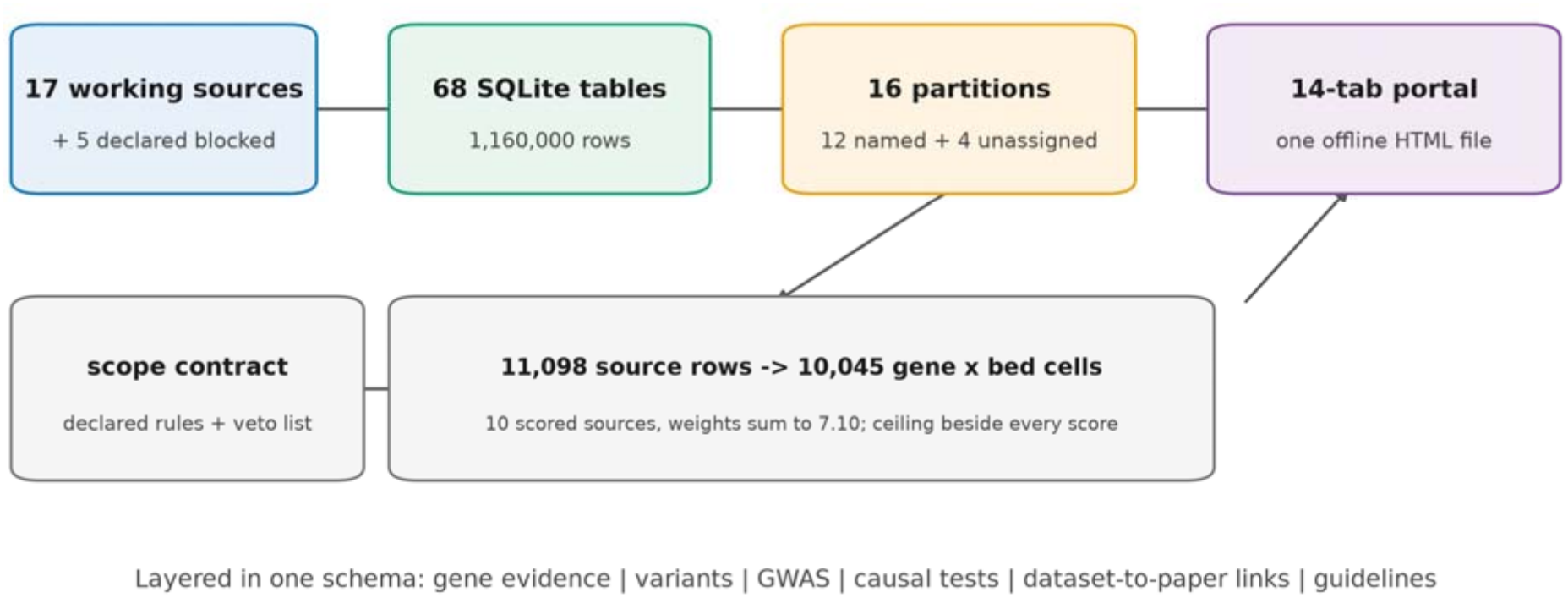
From public sources to permissible cross-bed comparisons. Seventeen public providers (18 working storage rows) plus five declared-blocked retrieval routes feed 68 SQLite tables; the scope contract resolves each row to one of 16 partitions, three scales are published with their ceilings, and the result is served as a 14-tab offline HTML file. **Alt text:** Flow diagram read left to right: 17 public providers (18 working storage rows) and 5 declared-blocked retrieval routes feed 68 SQLite tables; the scope contract maps each row to 16 partitions (12 named vascular beds and 4 unassigned classes); three scales with their coverage ceilings feed a 14-tab offline HTML portal.

**Figure 2.**
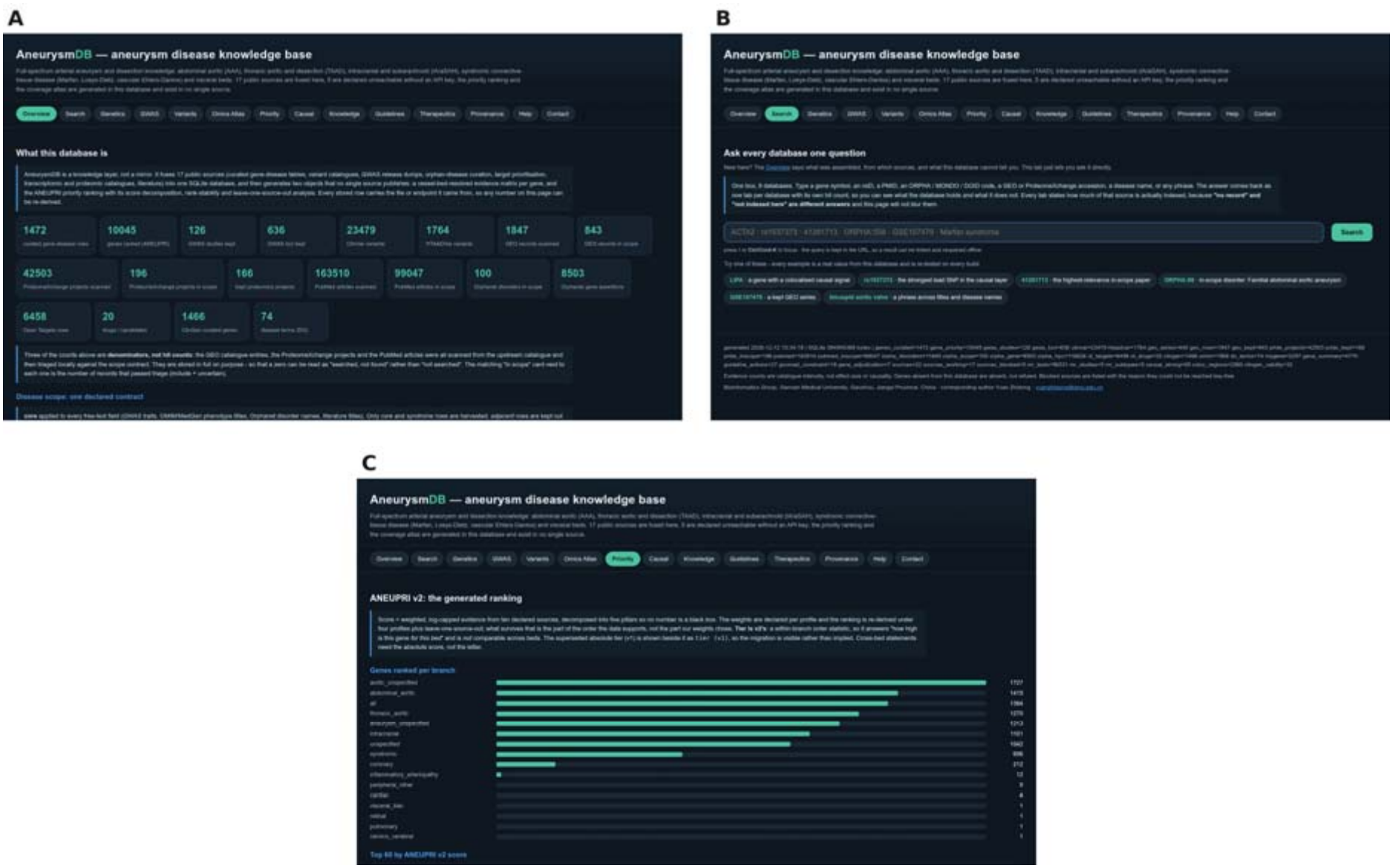
The portal in three panels. (A) Overview, (B) Search and (C) Priority, captured from the single-file release. Each panel is the same offline HTML opened from disk; the search box spans every table, and each view prints its own provenance. **Alt text:** Three screenshots of the single-file offline HTML portal: (A) Overview, (B) Search with a query box spanning every table, and (C) Priority, each view printing its own provenance.

**Table 1.** What the release ingests. ‘Retrieved’ is what the query or endpoint returned and local triage stored; ‘inside the phenotype definition’ is the subset that meets the scope contract. Counts differ in unit by source, and for PubMed and GEO are query yields rather than archive totals; units, retrieval routes and registry accounting are in Supplementary Note S1.

| **source** | **what it contributes** | **retrieved** | **inside the phenotype definition** |
|---|---|---|---|
| PubMed | titles and abstracts triaged to vessel beds | 163,510 | 99,047 |
| GEO | GEO records (GSE, GSM, GPL and GDS) | 1,847 | 843 |
| ProteomeXchange | projects | 42,503 | 196 |
| ClinVar | variant interpretations | 23,479 | all kept, vessel resolved locally |
| HTAADVar | thoracic aortic variants | 1,764 | all kept |
| Aneurysm Gene Database | curated gene evidence | 1,472 | all kept |
| GWAS Catalog | released associations | 636 associations | 126 study records |
| Orphanet | disorders, disease–gene assertions, HPO terms | 11,645 / 8,503 / 116,626 | 100 disorders |
| ClinGen | gene–disease validity, bulk curation | 3,658 / 1,466 | 32 pairs |
| Open Targets | gene–disease scores, druggability | 6,458 | all kept |
| OMIM | MIM–gene cross-references (not asserted gene–phenotype pairs) | 1,567 | all kept |
| mygene.info | gene summaries; PharmGKB accession proxy | 2,257 | all kept |
| Disease Ontology | resolved terms | 74 | all kept |
| eQTLGen | cis instruments | 23,645 | all kept |
| DISEASES | literature-mined disease–gene rows | 995 | restricted to the 72 in-scope DOIDs |
| GeneReviews | expert gene–disease entries with a PMID | 21 | all kept |
| MedGen | expanded phenotype concepts (OMIM mirror layer) | 170 | all kept |

Table 1 mixes units by source: records for sequence catalogues, studies for GWAS Catalog and assertions for ClinGen. Six PubMed esearch families returned 163,510 records, 99,047 inside the definition; five GEO families returned 1,847 GEO records from 440 distinct series, 843 records inside; the ProteomeXchange crawl returned 42,503 projects, 196 inside (0.46%). These are query yields, not censuses (PubMed held 41,588,149 records, GEO held 303,242 series, 2026-12-13). Other sources contribute records already meeting the definition: 23,479 ClinVar variant records (18,843 variation IDs), 1,764 HTAADVar records, 1,472 AGD aneurysm–gene pairs, 636 associations contributed by 88 of the 126 in-scope study records, 11,645 Orphanet disorders of which 100 are in scope, 6,458 Open Targets scores, 3,658 ClinGen validity pairs (32 in scope), and 1,567 OMIM MIM–gene cross-references, which carry no vessel-bed assertion and populate only residue bins.

These collapse to 11,098 source-level evidence rows and, after aggregation, 10,045 gene × bed cells over 4,770 distinct genes; symbols were validated against a pinned HGNC release (45,289 current symbols, 60,733 aliases) without altering stored values. The variant, causal and dataset layers sit in the same schema, so a single query can cross them.

A bed is a vascular territory rather than a vessel: the segmental unit a specimen is taken from, coarser than a named branch and finer than an organ, and the scale at which management is decided. A record that cannot be placed at this granularity goes to a residue bin rather than to the nearest named vessel.

16 partitions are in use. 12 are named beds (abdominal aortic, thoracic aortic, intracranial, coronary, syndromic disease and seven smaller anatomical groups); four are residue bins — vessel unresolved, named only ‘aneurysm’, named only ‘aortic’, and the pooled ‘all’ set — holding 5,873 rows, 53% of the evidence table. The bins are 1,805 ‘aortic’, 1,760 ‘all’, 1,242 ‘aneurysm’ and 1,066 unresolved; by source 1,708 Open Targets, 1,384 PharmGKB accession proxies, 1,294 ClinVar, 863 OMIM, 376 ClinGen, 134 AGD and 114 GWAS. The PharmGKB API is a blocked route (its v1 hostname withdrawn; releases are now ClinPGx downloads, not ingested), so these are accession proxies, not a harvested release.

Gene counts across the twelve named beds are uneven: three beds carry more than a thousand genes, seven fewer than fifteen, and four a single gene; single-gene rankings are uninformative but retained so every partition is reported under the same rule.

### 3.2 The score and its coverage-dependent bound

The evidence score is 100 × Σ w_s·strength_s / Σ w_s over the 10 scored sources, with declared four-tier weights summing to 7.10 and pinned to a formula version; it is the only score used for any comparison here. The portal’s within-bed A–D tier is positional on the pillar-added value (A top 1%, B next 4%, C next 20%, D remainder; ties by symbol), not a cross-bed score; its default ranking is 0.8 × evidence score + 20 × pillar, where the pillar is 1 for a strong or moderate causal class, 0.5 for a weaker one and 0 where the test is null, set to the bed mean where no instrument exists. Because instruments cover only part of the proteome unevenly across beds, the pillar remains separate from cross-bed comparisons. Both operands are released (score_v1 in results/aneupri_v2.csv, ceilings in results/evidence_scales.csv), so cells can be checked without recomputing the matrix. Lowering AGD from 1.00 to 0.95 leaves 18 of 21 and its three exceptions unchanged; three alternative weight profiles and a leave-one-source-out panel ship with the results.

With fixed weights and all ten scored sources in the denominator, the score has an upper bound set by source coverage: a bed receiving rows from one source cannot exceed 100 × w/Σw for that source, however strong its genes. The bound differs by bed: 73.9 thoracic, 47.9 abdominal and 40.1 intracranial. 153 of the 572 genes scored in more than one bed (27%) change their dominant bed once raw score is replaced by the fraction of its own ceiling. No gene approaches the bound: with every source at its strongest value, the highest reachable scores are 61.6, 35.6 and 34.2, so a fraction of the bound understates a gene by 15–26%. Normalising by the observed maximum would give 19 of 21, with CDKN2B-AS1 joining the expected bed and COL3A1 and COL4A2 remaining discordant; it is not used because the observed maximum depends on one gene, whereas the coverage bound depends only on which sources reach a bed.

Three quantities are therefore published from the same matrix and never collapsed into one (Table 2). A derived fourth quantity, the fraction of the ceiling, is the evidence score divided by its bed’s coverage bound; it governs every cross-bed comparison below.

**Table 2.** Three scales published from one matrix, and what each may and may not support.

| **scale** | **definition** | **what it may support** | **what it may not** |
|---|---|---|---|
| absolute score | 0.8 × evidence score + 20 × causal pillar, where the evidence score is 100 × Σ w_s·strength_s / Σ w_s over fixed weights and a pinned formula version; the portal ranking and the value the A–D grade is cut on | a within-bed ranking that also credits causal support; the A–D grade | a ranking across beds with different source coverage |
| within-bed percentile | midrank percentile inside the bed | ‘is this gene notable for its own bed’ | any cross-bed statement |
| absolute grade | A–D from cut-offs derived from the distribution of expert-validated genes | an absolute claim where an external reference exists | a claim about biology, or a grade in a bed with no reference |

The A cut-off sits at 28.352, B at 24.312, C at 12.968, and the top two grades require at least two sources; the portal prints each bed’s ceiling beside its ranking.

### 3.3 The portal

The portal is one HTML file of 38,313,984 bytes with its data embedded, so it opens from the filesystem without a server, login or network connection. Its 14 tabs follow the schema layers: Genetics (the gene × bed matrix with per-bed tiers), Causal (randomisation and colocalisation with instrument counts), Variants (ClinVar and HTAADVar with a concordance card), Guidelines (21 gene-specific recommendations) and Provenance (every source row with caveats and manifest).

Every table carries a provenance stamp naming its source file and every view can be exported; the 74 Orphanet disease-ontology terms resolved from that source are attached to their beds.

### 3.4 Where the three territories disagree

Three beds carry enough evidence to be compared: abdominal aortic, thoracic aortic and intracranial, with 1,415, 1,270 and 1,101 genes scored and ceilings of 47.9, 73.9 and 40.1. Every score below is expressed as a fraction of its own bed’s ceiling, so a bed covered by more sources cannot outrank another merely by being better covered. 3,110 genes carry evidence in at least one of the three beds (Table 3, Figure 3).

**Figure 3.**
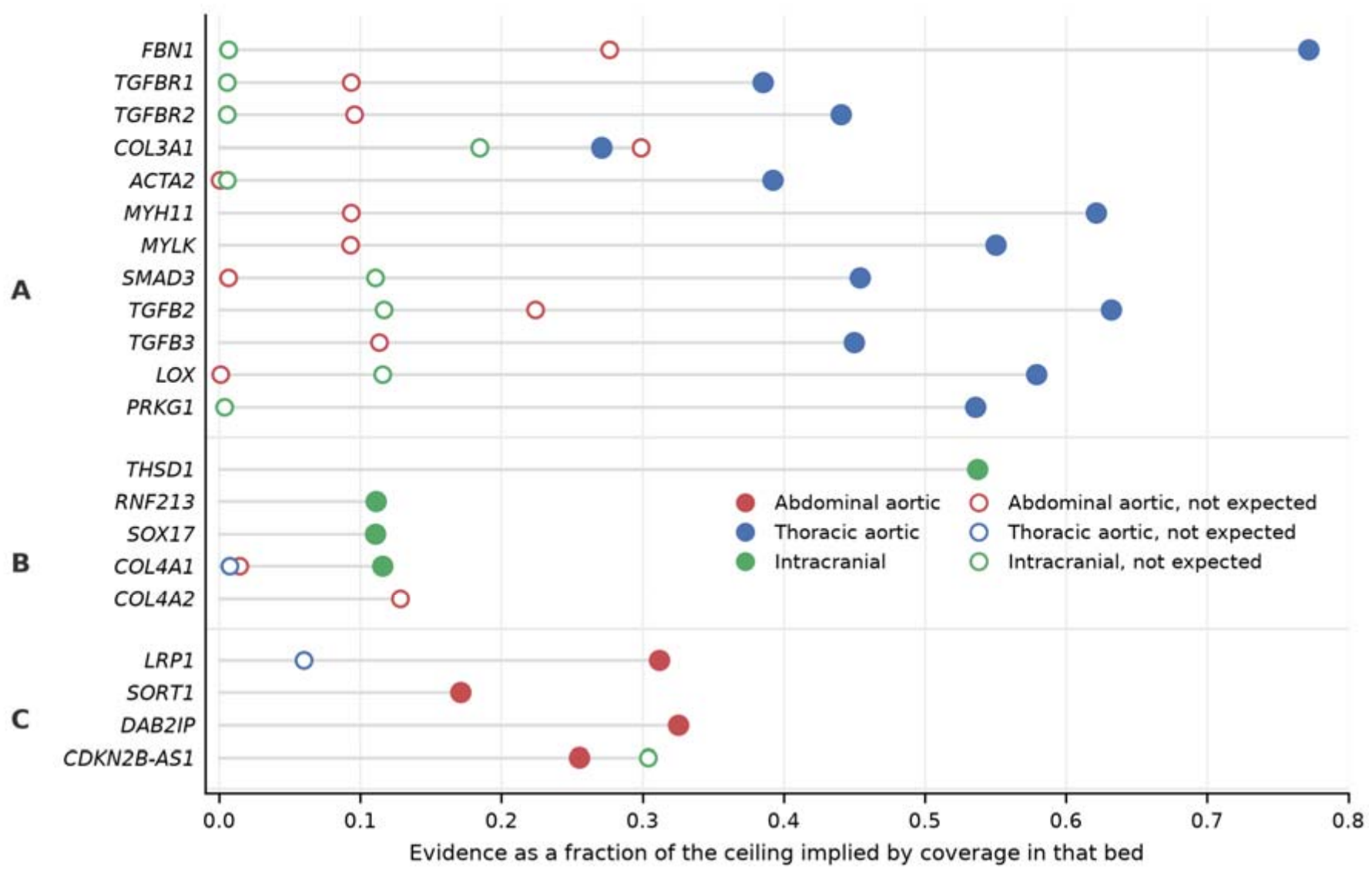
Reference genes against the ceiling of each bed. One row per gene; filled markers mark the bed clinical genetics predicts, hollow markers the other two; a bed with no evidence row is left blank rather than plotted at zero (the 18 dashes of Table 3). Fractions use the evidence score alone. A, thoracic aortic disease genes; B, intracranial aneurysm genes; C, abdominal aortic aneurysm genes. **Alt text:** Dot plot of reference genes grouped by expected bed (A thoracic aortic disease, B intracranial aneurysm, C abdominal aortic aneurysm), showing evidence as a fraction of the ceiling in the three beds; filled markers mark the expected bed, hollow markers the other two, and blank cells mark beds with no evidence row.

**Table 3.**
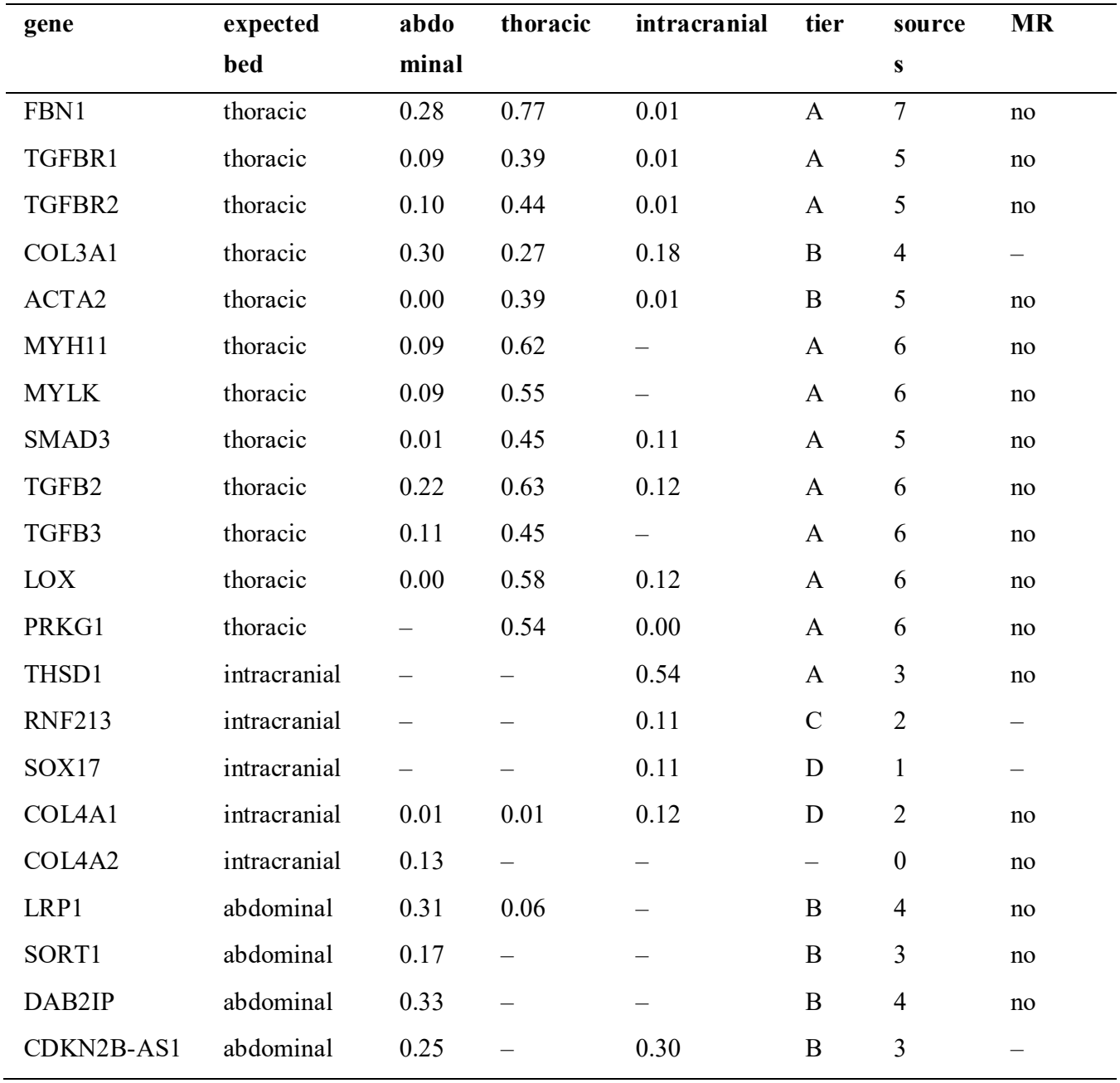
Reference genes, and the bed where their evidence is strongest. Values are the fraction of each bed’s ceiling; the expected bed is assigned by clinical genetics before any score was read; tier is the portal’s within-bed A–D band on the pillar-added value, unlike the fractions, which are the evidence score alone (not the absolute grade, cut-offs 28.352 / 24.312 / 12.968). Sources counts sources in the expected bed (0 is a counted zero); MR gives yes with colocalisation support (PP.H4 ≥ 0.5), no without it and – without a usable instrument for the expected bed’s outcome. A dash marks no evidence row; 0.00 a measured fraction below 0.005 (ACTA2 0.0004, LOX 0.001 abdominal; PRKG1 0.003 intracranial). No reference gene meets the joint FDR-plus-colocalisation criterion.

| **gene** | **expected bed** | **abdominal** | **thoracic** | **intracranial** | **tier** | **sources** | **MR** |
|---|---|---|---|---|---|---|---|
| FBN1 | thoracic | 0.28 | 0.77 | 0.01 | A | 7 | no |
| TGFBR1 | thoracic | 0.09 | 0.39 | 0.01 | A | 5 | no |
| TGFBR2 | thoracic | 0.10 | 0.44 | 0.01 | A | 5 | no |
| COL3A1 | thoracic | 0.30 | 0.27 | 0.18 | B | 4 | – |
| ACTA2 | thoracic | 0.00 | 0.39 | 0.01 | B | 5 | no |
| MYH11 | thoracic | 0.09 | 0.62 | – | A | 6 | no |
| MYLK | thoracic | 0.09 | 0.55 | – | A | 6 | no |
| SMAD3 | thoracic | 0.01 | 0.45 | 0.11 | A | 5 | no |
| TGFB2 | thoracic | 0.22 | 0.63 | 0.12 | A | 6 | no |
| TGFB3 | thoracic | 0.11 | 0.45 | – | A | 6 | no |
| LOX | thoracic | 0.00 | 0.58 | 0.12 | A | 6 | no |
| PRKG1 | thoracic | – | 0.54 | 0.00 | A | 6 | no |
| THSD1 | intracranial | – | – | 0.54 | A | 3 | no |
| RNF213 | intracranial | – | – | 0.11 | C | 2 | – |
| SOX17 | intracranial | – | – | 0.11 | D | 1 | – |
| COL4A1 | intracranial | 0.01 | 0.01 | 0.12 | D | 2 | no |
| COL4A2 | intracranial | 0.13 | – | – | – | 0 | no |
| LRP1 | abdominal | 0.31 | 0.06 | – | B | 4 | no |
| SORT1 | abdominal | 0.17 | – | – | B | 3 | no |
| DAB2IP | abdominal | 0.33 | – | – | B | 4 | no |
| CDKN2B-AS1 | abdominal | 0.25 | – | 0.30 | B | 3 | – |

Most of the thoracic panel peaks in one bed and nowhere else. FBN1, the Marfan gene, attains 0.77 of the thoracic ceiling, 0.28 abdominal and 0.01 intracranial; MYH11, TGFB2, LOX and MYLK stand at 0.55– 0.63 thoracic with at most 0.22 elsewhere, and the other thoracic genes sit at 0.27–0.54 and are strongest in the thoracic aorta in every case but one (COL3A1, abdominal). ACTA2 has a thoracic fraction (0.39) more than 900-fold its abdominal value (0.0004), the ratio marks a coverage floor, not a measured biological effect size. The intracranial panel mirrors this: THSD1, RNF213 and SOX17 carry no evidence in either named aortic bed, and the only named bed in which any of the three scores is intracranial. LRP1, SORT1 and DAB2IP reach 0.17–0.33 of the abdominal ceiling with no intracranial evidence.

Across the panel, 18 of 21 genes reach their highest fraction in the bed their clinical genetics assigns, against the one-in-three benchmark (exact binomial p = 1.1 × 10□ □, conditional on the panel, Section 2). Restricting to the nine genes with an evidence row in all three beds — ACTA2, COL3A1, COL4A1, FBN1, LOX, SMAD3, TGFB2, TGFBR1 and TGFBR2 — gives 8 of 9 agreements (one-sided exact binomial p = 9.7 × 10□ □): COL3A1 prefers the abdominal bed by 0.30 to 0.27, its thoracic evidence being variant-count mass (874 ClinVar variant rows and 221 HTAADVar records). CDKN2B-AS1 is strong in two beds (0.25 abdominal, 0.30 intracranial), absent from the third. Relaxing the normalisation alone, by comparing raw scores without ceilings, gives 20 of 21, with COL4A2 the sole exception; COL3A1 then agrees, 20.0 versus 14.3. Relaxing the panel assignment alone, by moving CDKN2B-AS1 to its intracranial peak, gives 19 of 21 (COL3A1, COL4A2). Both rules were fixed before scoring; both exceptions reflect coverage, not contradictory evidence. COL4A2 holds 0.13 of the abdominal ceiling and has no row elsewhere. With denominators and ceilings recomputed over retained sources, dropping ClinGen leaves 19 of 21. Dropping the four clinical-genetics sources — ClinGen, ClinVar, OMIM and Orphanet — together also leaves 19 of 21 (CDKN2B-AS1 and COL4A2 misses); dropping AGD as well leaves 20 testable genes of which 15 agree (extra misses COL4A1, TGFB2, TGFB3). On the four sources all three beds share (ceiling 100 each), 19 of 21 peak as expected (p = 8.4 × 10□ □), with COL3A1 and COL4A2 the only misses.

Strength per gene and depth per gene are recorded separately because they disagree. Depth counts literature annotations only: it is not effect size, quality or clinical certainty, and inherits publication bias. Breadth counts sources; depth is the largest number of distinct publication identifiers one source attributes to a gene–bed. Across 13 comparable bed pairs and 1,050 shared-gene observations, 75% differ by at least two-fold and 10 of 13 lean to one side (unadjusted sign-test p < 0.05; all 10 survive Benjamini–Hochberg correction; Figure 4): intracranial deeper than thoracic in 34 of 51 non-tied pairs (p = 0.024), abdominal than thoracic in 46 of 70 (p = 0.012), intracranial than abdominal in 49 of 78 (p = 0.031). Recomputing over the intersection of source sets (all three share AGD, GWAS Catalog, Open Targets and Orphanet; 99, 71 and 113 shared genes, 70, 51 and 78 non-tied pairs) gives p = 0.0115, 0.0241 and 0.0308 with unchanged directions; these three pairs are unchanged, so this control does not test their source-set sensitivity. The pairs are not independent; the two-fold threshold is descriptive and the test does not exclude publication bias.

**Figure 4.**
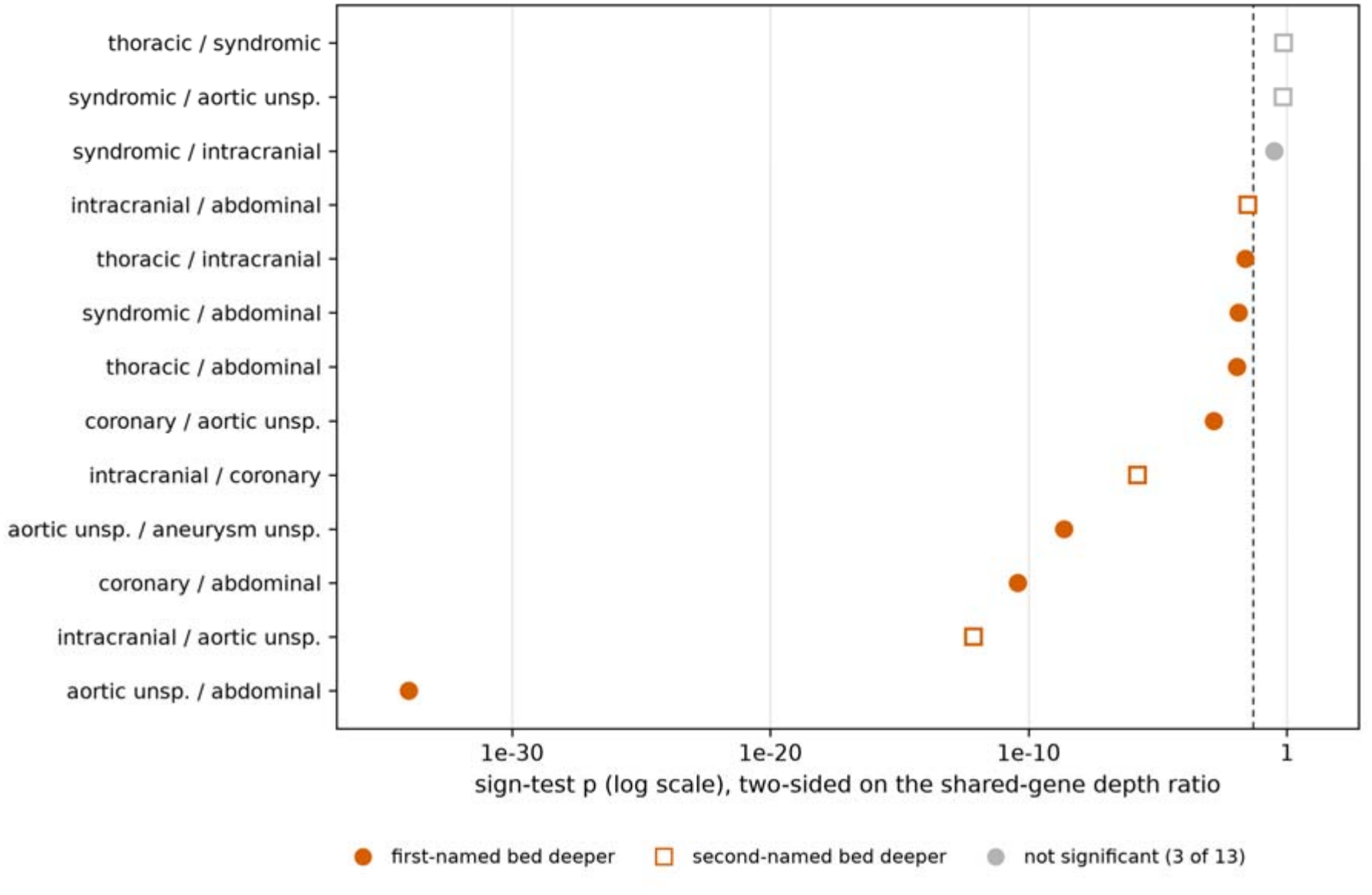
Shared genes, unevenly investigated. One point per tested bed pair, ordered by the two-sided sign-test p on the shared-gene depth ratio; marker shape indicates the bed with the deeper record, and vermilion marks pairs clearing p < 0.05 (a descriptive, unadjusted exploratory threshold). **Alt text:** Scatter plot of 13 tested vascular-bed pairs ordered by the two-sided sign-test p on the shared-gene depth ratio; marker shape indicates the deeper bed, and vermilion marks pairs with p < 0.05.

One locus, three named beds, four layers. CDKN2B-AS1 at 9p21.3 is the outstanding case: it appears in three named beds and in all four residue bins (the third named bed is the visceral-iliac group, where it is the only gene present). Its support is unequal: strongest in intracranial, present in abdominal, absent from thoracic. ClinVar files the interval under other phenotypes and none under aneurysm. The causal layer returns a nominal signal for the neighbouring CDKN2B (not CDKN2B-AS1, which has no usable cis instrument) in abdominal disease on a single instrument, and a null in thoracic disease.

Dataset-to-publication links. 34,089 links connect 33,430 deposited datasets to publication identifiers: 1,570 verified against the store’s own record, 248 against an external registry, 32,270 from the depositor’s self-reported field and 1 whose identifier did not parse. The relation is many-to-many, so the link is stored per accession; neither GEO nor ProteomeXchange provides a direct mapping.

### 3.5 Concordance with clinical management

Clinical management supplies an external clinical reading, because the guideline layer is not an input to the score and the two layers share upstream sources, not an independent replication. The 2022 ACC/AHA aortic disease guideline contributes 21 recommendations that name a gene; 15 are surgical-threshold statements, 14 of those name a diameter, and the eight genes carrying such a threshold all lie within the thoracic-dominant set (Table 4). Thresholds are 4.0–5.0 cm and vary by gene: ACTA2 at 4.2 cm with risk features and 4.5 cm without, PRKG1 at 4.0 and 4.2 cm, FBN1 at 4.5 cm with dissection-risk features and 5.0 cm otherwise, and the Loeys-Dietz genes at 4.0–5.0 cm. Two remaining recommendations (4.5 and 5.0 cm) apply where no genetic cause is identified.

**Table 4.**
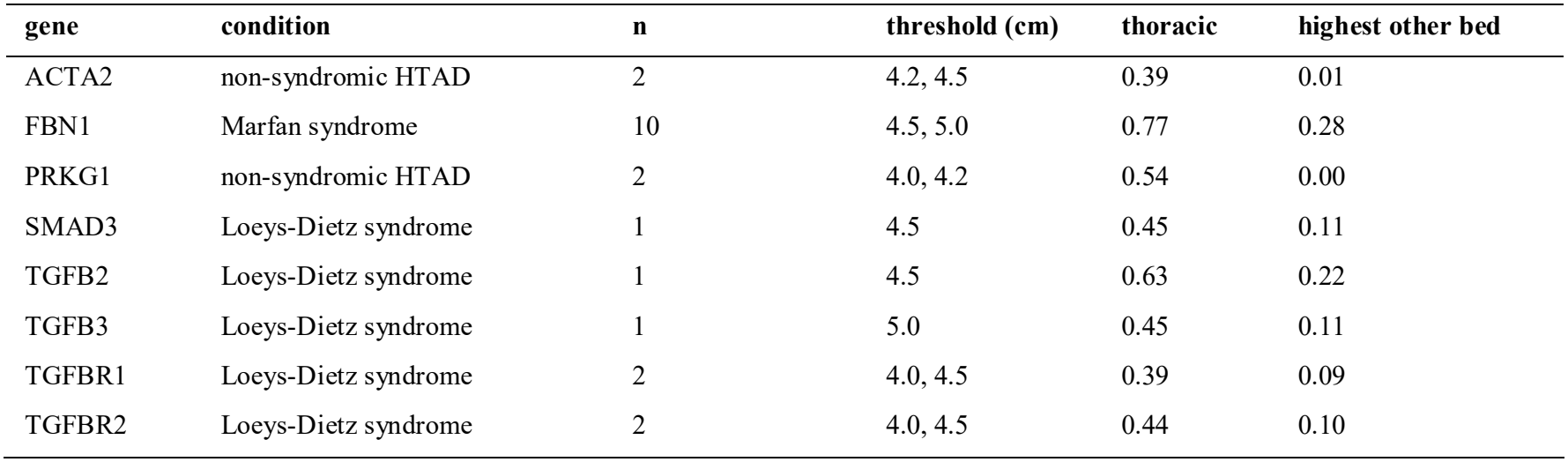
Gene-specific recommendations in the 2022 ACC/AHA aortic disease guideline, and where that gene’s evidence lies. n counts every guideline statement that names the gene; threshold gives the surgical diameters it sets; the last two columns give the gene’s evidence as a fraction of the thoracic ceiling and of the higher of its other two beds.

**Table 5.** What this release carries, against the resources a reader would otherwise use. A cell reading partial means the resource holds that layer for some records only; Open Targets is an evidence aggregator rather than a GWAS repository.

| **resource** | **unit** | **vessel bed** | **variant level** | **GWAS** | **causal** | **dataset↔paper** | **independent-study depth** |
|---|---|---|---|---|---|---|---|
| ClinVar | variant | no | yes | no | no | no | no |
| GWAS Catalog | association | trait term | no | yes | no | no | no |
| Open Targets | gene–disease score | no | no | partial | no | no | no |
| DisGeNET | gene–disease score | no | no | no | no | no | no |
| AGD | curated gene pair | 29 type labels | no | no | no | no | no |
| HTAADVar | variant | thoracic only | yes | no | no | no | no |
| AneurysmDB | gene × bed | yes, 12 named beds | yes, 25,243 variant records (23,479 ClinVar + 1,764 HTAADVar) | yes, 636 associations | yes, 56,531 tests | yes, 34,089 links | yes, per gene per bed |

Nothing comparable exists at the other two beds, and the evidence agrees. Intracranial aneurysm appears once in the whole guideline layer, as periodic cerebral imaging inside Loeys-Dietz syndrome, a consequence of a thoracic gene; no gene carries an intracranial threshold. Abdominal aneurysm is managed by ultrasound screening and repair at a fixed diameter; no gene carries an abdominal-specific threshold, although the FBN1 recommendation of 5.0 cm for the arch, descending thoracic or abdominal aorta covers the abdominal segment.

Causal evidence is unevenly distributed across beds for technical rather than biological reasons. Of 56,531 randomisation tests, 548 clear a 5% false-discovery rate: 531 abdominal, 12 in the IA subtype, 5 aneurysmal subarachnoid haemorrhage and none thoracic; among the 548 FDR-significant tests, the median uses two instruments and 199 are single-instrument. These are gene–dataset tests, not independent genes. With the Section 2 thresholds, 87 of the 14,281 abdominal genes with a test carry at least one surviving gene–dataset result, against 0 of the 13,913 thoracic genes and 7 of the 9,466 genes tested across the three intracranial subtypes; the strongest intracranial signal is SLC22A4 (strong causal class, FDR 0.0031, two instruments, maximum F = 2,614). This reflects outcome-GWAS availability and scale, phenotype definitions and eQTL tissue, not absent causal genes. The three intracranial subtypes share the Bakker GWAS, with FDR controlled within subtype; their hits are not independent confirmations. No reference gene passes the joint FDR-plus-colocalisation criterion. Single-instrument tests cannot assess horizontal pleiotropy; three FDR hits fail Steiger direction.

### 3.6 How it compares with existing resources

AGD is the closest curated aneurysm-specific catalogue and one this release absorbs: its 1,472 curated aneurysm–gene pairs across 30 aneurysm-type labels (29 after case-folding) carry top-tier weight (Section 2). In AGD a gene is recorded against an aneurysm type; here evidence is stored per gene × bed, so thoracic and abdominal support are separate, comparable cells. AGD folds records with unspecified vessel into a single ‘Aneurysm’ label, whereas this release keeps four unassigned bins visible (53% of rows), publishes the per-bed ceiling, and carries 56,531 causal tests as a first-class layer, of which 42 gene–dataset tests from 41 genes pass randomisation and colocalisation together (PP.H4 ≥ 0.8), 17 on a single instrument.

The distinction is one of scope, not completeness: each resource is fit for its purpose, but none resolves one gene across two vascular territories in a single record, so the comparison a clinician would want has to be assembled by hand and cannot afterwards be audited. Integrating AGD with thoracic-only HTAADVar makes it possible, and the residue bins together with the published ceilings make the result interpretable.

## 4 Discussion

An evidence base assembled from public clinical and statistical sources reproduces the vessel-bed partition used in clinical practice. Eight genes carry a genotype-specific surgical threshold in the 2022 ACC/AHA guideline and all eight lie in the thoracic-dominant set defined here, while the two beds managed without such thresholds are those where evidence is diffuse. The agreement is a validation rather than a discovery, because the reference genes were chosen for their known territory.

Where the layers disagree is more useful. Within the limits of current common-variant instruments and available outcome GWAS, abdominal aortic aneurysm carries most of the causal evidence in this release and, outside FBN1, has no genotype-specific management; the intracranial bed carries one strong exception among the genes this release scores there, SLC22A4; thoracic disease has genotype-specific management and no common-variant causal evidence. Table 3 ranks evidence within a bed, not clinical priority, and one ranked list would destroy the information that makes either useful.

A vessel dimension costs coverage, and the cost is reported: 53% of rows resist resolution to a bed. Folding them into the nearest named vessel would have yielded a more compact but misleading dataset; the four residue bins retain the magnitude of this unresolved assignment.

This is where the release departs from AGD, which resolves an unspecified vessel to a single “Aneurysm” label without reporting how much of its content that label holds, so a user cannot distinguish a placed record from an inferred one.

Consistency is not correctness (Table 6). 43 automated checks run at every build and none is optional: they re-derive the portal’s counts from SQL, the registry’s row counts from source tables, the scores from the evidence matrix, the symbol coverage from the resolved table and the legality of every bed pair from the matrix. A failure stops the build; what they establish is that the file agrees with itself, and four classes of curation error an internal check cannot detect follow, each with its safeguard:

**Table 6.** Four ways an evidence base can be wrong while passing its own tests.

| **family** | **how it appeared** | **why internal checks miss it** | **defence used** |
|---|---|---|---|
| wrong entity | a GWAS intergenic label scored as one gene; a second table hidden inside a single CSV creating genes named after column headers; a rat symbol in three human tables | the rows join cleanly and the counts reconcile | a pinned symbol authority, and a check that fails on any undeclared token |
| wrong place | the highest-weighted source filed in an unassigned bin instead of a bed | the row exists, the count is right, nothing is missing | an external standard; consistency has no notion of place |
| wrong version | two live rankings, the older carrying the canonical-looking name | both files are internally valid | a version stamp that is asserted, not a name that is trusted |
| wrong reading of a blank | a gene absent from a dataset that never tested it | an empty cell carries no provenance | the searched denominator stored beside the zero |

The placement error requires an external reference: it was caught by the ClinGen expert-panel validity assertions, whose vessel assignment is curated by the panel rather than derived by this pipeline’s text rule, after every internal check had passed.

### What the resource does not do

Depth counts records and not quality: decisive experiments and passing mentions each count once, so a depth ratio measures attention, not evidence strength, and annotation concentrates on well-studied genes (Haynes, Tomczak, and Khatri 2018). The absolute grade is unanchored where this release lacks a bed-specific reference: ClinGen covers syndromic and thoracic pairs but none abdominal or intracranial. Nearest-bed assignment of unresolved rows is not reported; splitting only the 3,047 matrix rows whose own label names a vessel class leaves the panel at 18/21 with the same exceptions (p = 1.1 × 10□ □), whereas adversarial allocation of all 5,873 residue rows to a competing bed lowers it to 10/21 (p = 0.12). The text assignment has not been validated against a manually audited sample, so no accuracy is claimed. Each bed assignment is an automated declaration not a curated judgement or a stand-alone clinical determination; downstream users should verify the original record.

Two limits belong to specific layers. The positive-control tissue panel does not pass in every tissue tested, so the arterial results are not uniformly more credible than whole blood; the dataset layer’s unverified links are self-reported ones, labelled rather than dropped so the verified subset stays measurable.

### Maintenance

The release is a static directory with a checksum manifest and requires no server or database administration; it is a fixed-version archive, and later releases will carry their own version DOI without altering the checksums of version 1.0.0.

## Acknowledgements

We gratefully acknowledge the researchers who submitted their data to the public databases used in this study and made them openly available.

## Author contributions

Suping Ding (Conceptualization [lead], Data curation [lead], Formal analysis [lead], Methodology [lead], Software [lead], Writing—original draft [lead]), Baoyu Gao (Data curation [equal], Methodology [equal], Software [equal], Writing— original draft [equal]), Jiahe Xie (Conceptualization [equal], Writing— review & editing [lead], Funding acquisition [lead]), and Zhidong Yuan (Conceptualization [equal], Funding acquisition [equal], Project administration [lead], Supervision [lead], Writing— original draft [equal], Writing—review & editing [equal]).

## Conflict of interest

The authors declare that they have no competing interests.

Ethics statement. This study analyses only publicly available secondary data; no institutional review-board approval or informed consent was required.

## Data and code availability

The scored release comprises aneurysmdb.sqlite, index.html (a self-contained portal, 38,313,984 bytes, with all tables embedded, which opens offline) and the source tree. They are freely available on Zenodo (Version 1.0.0, https://doi.org/10.5281/zenodo.25418227; Ding et al. 2026).

### Browsable copy

The portal can be opened directly by loading index.html in a browser, with no login or registration required; the page itself makes no network requests.

### Licence

The database and portal are released under CC BY 4.0. Rows keep the licence of the source they came from, and CC BY 4.0 does not relicense them; the data dictionary records the source of every column.

