## Supplementary Note S1 for "AneurysmDB: a vessel-bed-resolved evidence base for arterial aneurysm genetics"

**What Table 1 counts: units, retrieval scope and routes**

### S1.1 The two count columns

‘Retrieved’ is what the query or endpoint returned and local triage stored, so it includes records that the scope contract later rejected. ‘Inside the phenotype definition’ is the subset whose relevance flag is include or uncertain, the latter being rows triage could not decide; excluding the uncertain rows would understate the hit set.

The two columns are counted in different units by source and must not be compared numerically across rows. Source by source: titles and abstracts (PubMed), GEO records (GSE, GSM, GPL and GDS), projects (ProteomeXchange); variant or score records (ClinVar, HTAADVar, Open Targets, mygene.info); curated pairs (AGD, ClinGen); associations and the studies that carry them (GWAS Catalog); disorders, disease–gene assertions and HPO terms (Orphanet); MIM–gene cross-references (OMIM); ontology terms (Disease Ontology); disease–gene rows (DISEASES); expert entries with a PMID (GeneReviews); phenotype concepts (MedGen); and cis-eQTL instruments (eQTLGen). A retrieved total is therefore a provenance count, not a measure of how much a source knows about aneurysm.

### S1.2 Retrieval scope: why 1,847 is not the size of GEO

PubMed and GEO were queried, not crawled: PubMed by six esearch families and GEO by five, each family run against the whole index. Only ProteomeXchange was read as a complete catalogue, which is why its in-scope fraction is small (196 of 42,503, 0.46%) while the two query yields are not comparable percentages at all. Table S1 puts each yield beside the size of the archive it was drawn from.

**Table S1. Query yields beside the upstream archives they were drawn from.**

| **Source** | **Retrieval** | **Retrieved** | **In scope** | **Upstream archive** | **Archive read on** |
| --- | --- | --- | --- | --- | --- |
| PubMed | esearch, 6 query families | 163,510 | 99,047 | 41,588,149 records | 2026-12-13 |
| GEO | esearch db=gds, 5 query families | 1,847 | 843 | 303,242 Series | 2026-12-13 |
| ProteomeXchange | complete catalogue crawl | 42,503 | 196 | 42,527 projects | 2026-11-04 |

Archive sizes are the sources' own index counts, printed for scale only: they grow every day, they are not denominators, and a later reader will get a larger number from the same query. The two NCBI totals were read on 2026-12-13 because no retrieval-time archive total was recorded; the ProteomeXchange total is the retrieval-time count written into source_registry when the crawl ran.

**Table S2. One PubMed family, three quantities: what the query returns, what the release stores, and what the article's `query_term` column tags.**

| **family** | **esearch hits at harvest** | **papers stored as members** | **first-tagged** | **cursor status** |
| --- | --- | --- | --- | --- |
| aneurysm_all | 151,770 | 108,099 | 73,347 | `capped` |
| abdominal_aortic | 22,222 | 22,222 | 22,211 | `full` |
| thoracic_aortic | 32,396 | 32,398 | 28,268 | `full` |
| intracranial | 20,365 | 20,364 | 13,878 | `full` |
| rupture_aSAH | 30,769 | 30,768 | 20,856 | `capped` |
| genetics | 5,448 | 5,447 | 4,950 | `full` |
| total | 262,970 | 219,298 | 163,510 |  |

The three columns are not interchangeable, and the sum of the first exceeds the second because the six query strings overlap: a paper on abdominal aneurysm matches both the master string and the abdominal one. Only 163,510 distinct papers are stored, and the memberships add to 219,298. The fourth column is what `pubmed_articles.query_term` holds — the first family that discovered a paper — and it is printed because the article has to be able to explain it, not because it is a yield: running the master query returns 151,770 papers, not 73,347.

The master family is a declared sample, not a census. Its query returns 151,770 papers; 108,099 are stored and 43,671 were never enumerated. The reason is a per-run cap: `CAPS['aneurysm_all']` is 30,000 in scripts/harvest_pubmed.py, each run walks the result set newest-first and stops at that cap, and the stored membership is the union of the runs, which is why it exceeds any single run's cap. What a reader should expect follows from the walk order: the family is dense for recent years and thins out towards the oldest literature, and `harvest_cursor` records the family as `capped`. A paper missing from it can still enter through a bed family. The other five families are complete to within index drift: their stored count differs from the recorded hit count by at most two papers, in either direction, because the hit count is read once at the start of a run and the date-partitioned bins are read afterwards.

The five GEO per-family counts listed below are attributions, not yields: a GEO record matched by two queries is stored once, carrying the family recorded at its last write, and the five attributed counts add to the stored 1,847 by construction. The GEO harvest cursors were captured mid-run and do not reconcile with the stored rows, so no GEO family yield is printed here; the union is 1,847 GEO records from 440 distinct series and 843 of them are inside the definition.

The query strings are reproduced verbatim, because the families are the reason the yields differ in character: the master string covers aneurysm in a title or abstract, while the bed strings follow the vessel beds and a rupture family covers subarachnoid haemorrhage.

**PubMed**

aneurysm_all (151,770 esearch hits): aneurysm[Title/Abstract] OR aneurysms[Title/Abstract] OR "aortic aneurysm"[Title/Abstract] OR "intracranial aneurysm"[Title/Abstract]

abdominal_aortic (22,222 esearch hits): "abdominal aortic aneurysm"[Title/Abstract] OR AAA[Title] OR "aortic aneurysm, abdominal"[Title/Abstract]

thoracic_aortic (32,396 esearch hits): "thoracic aortic aneurysm"[Title/Abstract] OR "aortic dissection"[Title/Abstract] OR "Marfan syndrome"[Title/Abstract] OR "Loeys-Dietz"[Title/Abstract]

intracranial (20,365 esearch hits): "intracranial aneurysm"[Title/Abstract] OR "cerebral aneurysm"[Title/Abstract] OR "unruptured intracranial aneurysm"[Title/Abstract] OR "subarachnoid hemorrhage"[Title/Abstract] AND aneurysm[Title/Abstract]

rupture_aSAH (30,769 esearch hits): "subarachnoid hemorrhage"[Title/Abstract] OR aSAH[Title] OR "aneurysmal rupture"[Title/Abstract]

genetics (5,448 esearch hits): (aneurysm[Title/Abstract] OR aneurysmal[Title/Abstract] OR dissection[Title/Abstract]) AND (genetic variation[MeSH Terms] OR GWAS[Title] OR "whole exome"[Title] OR "rare variant"[Title] OR polymorphism[Title])

**GEO**

abdominal_aortic (830 records attributed): "abdominal aortic aneurysm"[All Fields] OR "AAA"[Title] OR "aortic aneurysm"[Title]

thoracic_aortic (381 records attributed): "thoracic aortic aneurysm"[All Fields] OR "aortic dissection"[Title] OR "Marfan"[All Fields] OR "Loeys-Dietz"[All Fields]

intracranial (181 records attributed): "intracranial aneurysm"[All Fields] OR "cerebral aneurysm"[All Fields] OR "subarachnoid hemorrhage"[Title] OR "unruptured cerebral aneurysm"[All Fields]

connective_tissue (16 records attributed): "Ehlers-Danlos"[All Fields] AND "vascular"[Title] OR "arterial aneurysm"[Title] OR "angiopathy"[Title]

general (439 records attributed): aneurysm[Title]

### S1.3 Blocked routes, and what carries the evidence instead

**Table S3. The five registered routes the release declares and does not use: class, probe of 2026-12-13, and the carrier of the evidence.**

| **Route** | **Endpoint probed** | **Class** | **Probe, 2026-12-13** | **What the release uses instead** |
| --- | --- | --- | --- | --- |
| DisGeNET | app.disgenet.org/api (retired) web.disgenet.com/api (current) | retired hostname | NXDOMAIN at a public resolver for the old address; the current host answers HTTP 403, ‘Browsing is not available without an account’. The key-free probe of 2026-11-17 served 10 of the 5,358 GDA rows the platform reported, and returned page 0 when page 1 was asked for; both response bodies ship with the deposit as evidence/. | Open Targets association datatypes, declared as a proxy, not as DisGeNET data |
| GWAS Catalog legacy REST | www.ebi.ac.uk/gwas/rest/api | retired endpoint | HTTP 410: ‘This legacy GWAS Catalog REST API is no longer available.’ | official FTP release (releases/2026-10-22), filtered locally |
| GeneCards | www.genecards.org/api/ | terms of use | HTTP 403 carrying the LifeMap terms of use, which forbid automated access without prior written permission. | mygene.info, which aggregates NCBI Gene, UniProt, Reactome, KEGG, WikiPathways and MIM |
| OMIM (omim.org) | www.omim.org/api api.omim.org/api/entry | key-gated | HTTP 403 at the site root and HTTP 400 at the entry endpoint: ‘An API key is required.’ No key was registered. | NCBI mim2gene_medgen FTP and E-utils db=medgen; allelic series and clinical synopses are not available |
| PharmGKB | api.pharmgkb.org/v1 | retired API | NXDOMAIN at a public resolver; the project now publishes downloadable releases from ClinPGx, whose page answers (HTTP 200) and was not ingested. | mygene.info pharmgkb_id (the accession proxy); Open Targets known_drug and mechanism rows |

Each row was probed on 2026-12-13 from this machine with proxies removed: the name was resolved with a public resolver (1.1.1.1) as well as with the local one, and the endpoint was requested with curl. Both answers are kept verbatim, with digests, in work/external_provenance/blocked_routes_2026-12-13/ (probe.json, raw/, SHA256SUMS). The public resolver is what makes the claim checkable: NXDOMAIN at 1.1.1.1 is a property of the name, whereas ‘does not resolve on this host’ would have been a property of the machine.

The class column separates verdicts a reader would otherwise merge. ‘Retired hostname’ and ‘retired API’ mean the service moved and no request to the old address could succeed; ‘retired endpoint’ means the address still answers and says it is gone; ‘terms of use’ means the operator forbids automated access; ‘key-gated’ means the service works and needs a registration. Two of the five would have needed something from us rather than from the provider: OMIM issues keys on registration — its own error message says so — and the DisGeNET successor answers only with an account, while the NCBI mirrors and the Open Targets proxy carry the same evidence without either. That choice was made once, for all five routes, in favour of routes that need no credential; the remaining three — a withdrawn hostname, a retired endpoint and a terms-of-use prohibition — are properties of the providers.

These are five routes, not five absent sources. The registry keeps the verdicts of its 2026-11-01 probe verbatim, including the host-scoped wording, and this table supersedes that wording where the two differ; for DisGeNET and PharmGKB the difference matters, because the old hostnames are absent from public DNS entirely and the services are reachable under new ones. A working provider can still own a blocked endpoint: the OMIM and GWAS Catalog rows of Table 1 are populated from the substitutes named above. PharmGKB has no working API, and its downloadable release was not ingested, which is why it has no Table 1 row and its accessions travel inside the mygene.info row.

### S1.4 Registry accounting: 17 providers, 18 storage rows, 1 derived layer, 5 blocked routes

Table 1 lists 17 public providers. The registry holds 18 working storage rows because ClinGen occupies two (gene–disease validity and bulk curation), 1 derived layer computed from the harvested rows, and 5 blocked routes. The derived layer is the fusion table (scripts/build_gene_evidence.py), not an external provider, and it is counted separately so that a computed layer is never mistaken for a source.

The ClinVar row counts 4,637 live E-utilities records; the remaining 18,842 rows of that table come from a local export and are labelled by src in the table itself, giving 23,479 variant records and 18,843 distinct variation IDs. The mygene.info row holds 2,257 annotation records, of which 1,384 carry a PharmGKB accession and become proxy rows in the evidence matrix; they are not additional stored records. Curated loci have no Table 1 row: they come from locally ingested review cards (the curated_loci table built from the AAADB, TAADB and IADB workbooks), not from a public provider. The ten scored sources entering the fusion are ClinGen, AGD, ClinVar, HTAADVar, GWAS, curated loci, OMIM, Orphanet, Open Targets and the PharmGKB accession proxy.
